# Uniqueness of Interior Stationary Points of the Population Likelihood for the CFN Quartet and the 3-Leaf Jukes-Cantor Star

**DOI:** 10.64898/2026.12.17.774972

**Authors:** Max Hill, Sebastien Roch

## Abstract

We consider the problem of estimating the branch lengths of a phylogenetic tree using maximum likelihood estimation, assuming i.i.d. sequence data arising from a Markov substitution model. We focus on the case where the true tree topology is known and where one has access to perfect data (i.e., infinitely long sequences). We prove that the vector of true branch lengths is the unique interior stationary point of the population log-likelihood in two fixed-topology models: the Cavender-Farris-Neyman model on a fixed binary 4-leaf tree topology and the Jukes-Cantor model on a 3-leaf tree.

## 1 Introduction

The method of maximum likelihood is perhaps the most common method for estimating phylogenetic trees from molecular sequence data. Given an alignment of *n* sequences, a phylogenetic tree *T*, and a Markov substitution model, the likelihood function maps the continuous parameters (e.g., branch lengths, transition probabilities, etc) to the probability of the observed alignment [20, 21]. Optimizing this function over both the discrete tree topology and the continuous parameters is the basis for some of the most widely-used tree estimation software in molecular phylogenetics, including `RAxML` [43, 33], `PhyML` [25, 26], `FastTree 2` [40], and `IQ-TREE` [37, 35, 48].

In this setting, the likelihood function is non-concave and may have a huge number of complex stationary points [23]. However, evidence from simulations suggests that given the true tree topology and sufficiently large data, the likelihood surface tends to appear unimodal in the biologically meaningful region of parameter space (i.e., where all branch lengths are positive). A conjecture of this nature was presented by Olivier Gascuel at the 2024 ICERM workshop *Theory, Methods, and Applications of Quantitative Phylogenomics*, which we paraphrase here:

### Conjecture 1.

*Consider site-pattern frequency data arising from a Markov substitution model on an n-leaf phylogenetic tree T. Assume that the topology of T is known and the data is ‘perfect’ in the sense that it consists of infinitely long sequences. Then the likelihood function, understood as a function of the branch lengths, admits a unique biologically feasible local maximum, namely the global maximum corresponding to the true branch lengths of T*.

The significance of this conjecture is that it is a necessary condition for the statistical consistency of search algorithms which implement likelihood maximization. We emphasize that what is in question is *not* whether maximum likelihood estimation is consistent in theory: for sequence data obtained from a Markov substitution model on a tree, maximum likelihood is known to be statistically consistent under relatively general conditions [6, 46]. Instead, Conjecture 1 is about the propensity for heuristic searches involving fixed-topology branch-length optimization to converge to spurious local optima.

In this paper, we show that Conjecture 1 holds for 3-leaf trees under the Jukes-Cantor (JC) substitution model, as well as for unrooted binary quartets under the Cavender-Farris-Neyman (CFN) model, provided that sites are independent and identically distributed.

The paper is organized as follows. In the remainder of Section 1, we discuss the distinction between finite and perfect data, and summarize previous work relevant to Conjecture 1. In Section 2 we sketch the substitution models and state our two main theorems. In Section 3, we introduce key functions and identities used in both proofs. In Section 4, we sketch the overall strategy of our proofs, which we illustrate through a comparison with several simpler problems. In Section 5, we present our proof of our main result for binary quartets under the CFN model, and in Section 6 we present the proof for 3-leaf star trees under the JC model.

### 1.1 Finite data vs. perfect data

In the setting of phylogenetic tree estimation, the question of when hill-climbing algorithms are guaranteed to converge to a unique global optimum was raised first in [22]. The authors showed that the *one-dimensional likelihood*—obtained by restricting the likelihood function to a single edge parameter—admits a unique maximizer for a binary 4-leaf tree under the F81 substitution model. More recently, [18] showed that for both JC and F81 models, the one-dimensional likelihood function always has at most one stationary point (namely, the global maximizer), but that this does not hold for K2P or other, more sophisticated substitution models. However, the existence of a unique stationary point for the one-dimensional likelihoods is not sufficient to establish an analogous result for the unrestricted likelihood function [44, 18].

Indeed, for *finite* sequence data, the likelihood function may have multiple local maxima. This possibility was suggested by [24], and the first explicit example was constructed by [44] for binary 4-leaf trees under the CFN model. Further examples were obtained by [7], who found families of datasets for which the likelihood function attains multiple or even infinitely many local maxima. More recently, [23] used tools from numerical algebraic geometry to measure the algebraic complexity of the likelihood-maximization problem. They found that for generic data, the number of complex stationary points of the likelihood function increases rapidly with both the number of leaves and the complexity of the substitution model. For example, given a 3-leaf tree under the JC model, the number of stationary points is 23; for a binary 4-leaf tree it is at least 17,332.

Nevertheless, simulations under the JC model suggest that when optimizing branch lengths on the true tree topology, the presence of multiple local maxima is rare, and becomes less frequent as sequence length increases [41]. Thus, one motivation for analyzing the case of “perfect data” considered by Conjecture 1 is that it may serve as an approximation for the setting where the data is sufficiently large that the empirical site-pattern frequencies are close to their expected values with high probability [7]. On the other hand, if the likelihood function has multiple local maxima in the infinite-data setting, then the continuity of the likelihood function suggests that the presence of multiple local maxima will be a concern in the large finite data setting as well.

### 1.2 Previous work on uniqueness of likelihood stationary points

Due to the algebraic complexity of the likelihood-maximization problem, most of the theoretical work relevant to Conjecture 1 pertains to small trees with 3 or 4 leaves, often under simplifying assumptions of the DNA mutation process. The conclusion of Conjecture 1 is known to hold under the CFN model for 3-leaf trees, both with a molecular clock assumption [49, 12], and without [12, 30, 29], as well as under a more general binary latent class model [1]. It has also been proven for 4-leaf trees for the CFN model under the assumption of a molecular clock [8, 11]. To our knowledge, the conjecture has not been proven to hold in any cases other than these. We review the relevant literature here.

#### CFN model

For 3-leaf trees under a molecular clock assumption (i.e., with all leaves equidistant from the root), formulas for the maximum likelihood estimate under the CFN model were first derived in [49]. These results were simplified and extended to variable rates in [12], assuming a molecular clock. In particular, it is easily seen from the proof of Theorem 2 in [12] that the conclusion of Conjecture 1 holds in that setting.

The conclusion of Conjecture 1 is also known to hold for the case of unconstrained 3-leaf CFN trees (i.e., without the molecular clock assumption). This case was considered briefly in [12]; there, the authors recognized the problem as a special case of the multinomial distribution. However, for finite data, the problem is more complicated than this characterization suggests. In particular, it was shown in [32] that the data must satisfy certain semialgebraic constraints for the maximum likelihood tree to have positive branch lengths. Complete characterizations of the maximum likelihood estimate were later obtained in [29, 30], which apply to both finite- and infinite-data settings. Generalizing beyond the CFN model, the authors of [1] presented a careful analysis of the likelihood geometry of the *binary latent class model* (for which the 3-leaf CFN model is a submodel); their results establish that the likelihood function has a unique local maximum in the interior of the model, provided that the data does not lie on the model boundary.

For binary 4-leaf trees under the CFN model, uniqueness results have been established under the assumption of a molecular clock in [8, 11]. The case of ultrametric trees with balanced topology (e.g., ((12)(34))) was treated by [8], who exploited branch-length symmetries to find an explicit rational expression for the unique stationary point of the likelihood ([8, Theorem 3]); their solution holds for generic positive data. The more difficult case is when the tree has caterpillar topology (e.g., (((12)3)4)). In that case, [11] showed that no general analytic expression exists for the stationary points of the likelihood; nonetheless, the authors were able to overcome this difficulty, establishing that for strictly positive data, the likelihood function has exactly one stationary point in the biologically relevant region (where all site-pattern probabilities are positive), and that it is a maximum. In both cases, the conclusions extend from finite data to perfect data, and since every rooted binary 4-leaf tree has either balanced or caterpillar topology, the two cases together establish the conclusion of Conjecture 1 for all binary ultrametric 4-leaf trees. We are not aware of any work that addresses the case of an unconstrained 4-leaf tree (i.e., without the molecular clock assumption), which we consider in this paper.

The latter case of ultrametric trees with topology (((12)3)4) is of present interest because the main difficulty—the lack of a general expression by radicals for the stationary points of the likelihood—is one we face in the cases considered in this paper. As such, it is worth sketching the approach taken by [11] which, although different from the approach taken in the present paper, is elegant and insightful in its own right. The authors first show that for positive data, the likelihood function has at most 9 stationary points (cf. Theorem 3 in [11]). They then partition a subset of its domain into 14 regions based on the signs of its input parameters and, using a compactness argument, show that 9 of these regions contain stationary points. Consequently, each of the 9 regions contains exactly one stationary point. They then show that exactly one of these 9 regions has all positive site-pattern probabilities, which gives their uniqueness result.

More recently, progress has been made for general *n*-leaf trees under the CFN model by [14], who showed that for trees with sufficiently short branch lengths, the population likelihood surface is strongly concave close to the true parameter; in [15] the same authors showed that this property leads to statistical guarantees for convergence of coordinate-maximization algorithms, provided the algorithm is initialized sufficiently close to the true parameter.

#### JC model

For the JC model, the only relevant theoretical work we are aware of pertains to the case of 3-leaf trees, for which partial progress has been made. Assuming a molecular clock, [10] showed that the likelihood for a rooted 3-leaf tree has at most 11 solutions. This work was extended by [2], who further showed that if the data lies within a certain semialgebraic region, the likelihood function has a unique interior stationary point. Translated into the perfect data setting, their result verifies Conjecture 1 for rooted 3-leaf JC trees that satisfy certain branch length inequalities. Without the molecular clock assumption, [39] derived analytic expressions for the maxima of the likelihood function restricted to the boundary of the parameter space, where at least one branch has length zero or infinity.

We note that for 3-leaf JC trees, a stronger result than Conjecture 1 is thought to hold: more than two decades ago, Contois and Levy conjectured that, for arbitrary data, the likelihood function admits at most one biologically feasible local maximum [16, Conjecture 18.12]. This conjecture remains open.

#### Gaussian tree models

A general result closely analogous to Conjecture 1 was proved in the setting of Gaussian tree models by [17, Informal Theorem 1]. In particular, [17] showed the true parameter is the unique stationary point of the population log-likelihood restricted to the parameter space with edge correlations in (0, 1). However, the proof in [17] relies on properties of the Gaussian distribution that do not apply to the substitution models used in phylogenetics, and thus a different proof strategy is required to resolve Conjecture 1.

## 2 Models and main results

### 2.1 The substitution models and fidelities

Here we briefly sketch the two Markov substitution models considered in this paper, the Jukes-Cantor (JC) model and the Cavender-Farris-Neyman (CFN) model; more detailed descriptions will follow later. Let *T* = (*V*_*T*_, *E*_*T*_ ) be a (rooted) phylogenetic tree with leaves labeled bijectively by [*n*] and with branch lengths 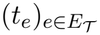, where *t*_*e*_ *>* 0 for all *e ∈ E*_*T*_ .

Under the JC model, the state space is {`A`, `C`, `G`, `T`}, and under the CFN model it is {+1, *−*1}. In both models, we assume the root distribution is uniform. For an edge of *T* with branch length *t >* 0, the probability of transitioning from state *i* to state *j* under the CFN model is

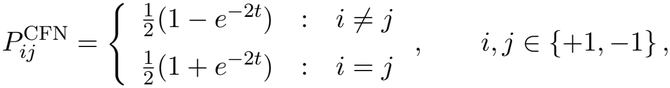

and for the JC model, the transition probability is

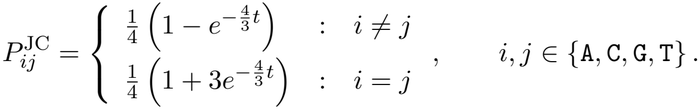

Branch lengths are measured in expected number of Markov state transitions. Since Markov state transitions model DNA mutation events, we regard the edge parameters as ***biologically feasible*** if and only if all the branch lengths are positive real numbers. For our analysis, it will be convenient to reparameterize the edge parameters from branch lengths to ***edge fidelities***, defined as

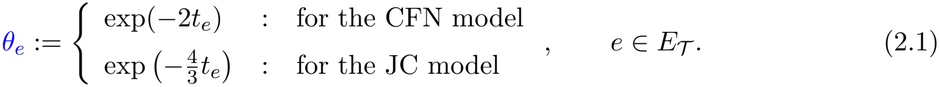

Under this parameterization, the edge parameters are biologically feasible if and only if 0 *< θ*_*e*_ *<* 1 for all *e ∈ E*_*T*_ . A vector of edge fidelities 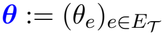 satisfying this condition is said to be in the ***interior*** of the parameter space.

### 2.2 The population log-likelihood

Fix a tree topology and a substitution model. Let *X* = (*X*_1_, …, *X*_*n*_) be the random vector of states at the *n* labeled leaf vertices of *T*, with *X* taking values in the set

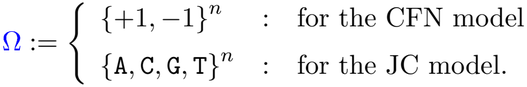

Let *p*_***θ***_ denote the probability mass function of *X* when *T* has edge fidelities 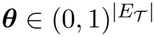. Letting ***θ***^*⋆*^ denote the vector of true edge fidelities of *T* and ***θ*** a candidate vector, the ***population log-likelihood (PLL)*** is

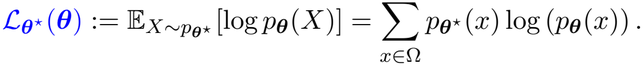

The PLL represents the log-likelihood of the data in the limit where one has infinitely many samples, i.e., the case of infinitely-long DNA sequences considered in Conjecture 1.

### 2.3 Statement of our main results

The difference between the PLL of true and candidate parameters is

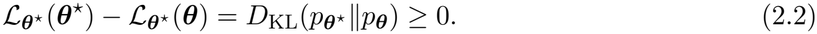

Thus, the true parameter ***θ***^*⋆*^ is a global maximizer. We ask whether a stronger condition holds:

> *Is* ***θ***^*⋆*^ *the only stationary point in the biologically feasible region of parameter space?*

We will show that for all binary 4-leaf trees under the CFN model, and all 3-leaf trees under the JC model, the answer to this question is yes. This excludes not only nontrue local maxima, but also interior saddle points and local minima.

The two main results proved in this paper are the following:

#### Theorem 1

(4-leaf CFN trees). *Let* ***θ***^*⋆*^ ∈ (0, 1)^5^, *and let* 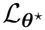 *denote the PLL, under the CFN model, for an unrooted 4-leaf tree with a fixed binary quartet topology and with edge fidelities* ***θ***^*⋆*^. *If* ***θ*** ∈ (0, 1)^5^ *is a stationary point of* 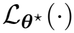, *then* ***θ*** = ***θ***^*⋆*^.

#### Theorem 2

(3-leaf JC trees). *Let* ***θ***^*⋆*^ ∈ (0, 1)^3^, *and let* 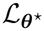 *denote the PLL, under the JC model, for a 3-leaf phylogenetic tree with edge fidelities* ***θ***^*⋆*^. *If* ***θ*** ∈ (0, 1)^3^ *is a stationary point of* 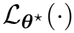 *then* ***θ*** = ***θ***^*⋆*^.

The coordinate change from branch lengths to fidelities in Eq. (2.1) is a smooth bijection from 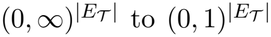 with nonsingular Jacobian. Thus, the same stationary-point uniqueness conclusions hold if we regard 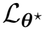 as a function of positive branch lengths. Hence, Theorems 1 and 2 prove that Conjecture 1 holds for unrooted binary quartets under the CFN model and 3-leaf star trees under the JC model.

## 3 Key tools used in both proofs

In this section we introduce key tools that will be used in the proofs of both Theorems 1 and 2. Define the ***rescaled density*** to be

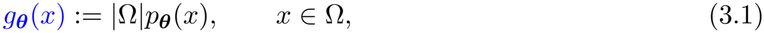

and define the ***ratio function***

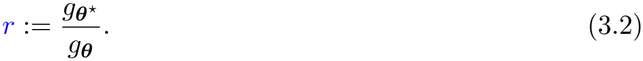

We note that *r* is well-defined for the models considered in this paper since *g*_***θ***_ is strictly positive (see Remarks 6 and 19 below).

Further, we equip the space of real-valued functions on Ω with the ***uniform inner product***

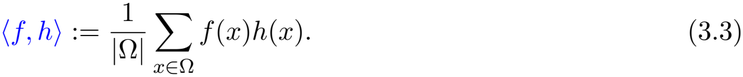

Our first lemma is the crucial bridge between the likelihood optimization problem and the linear-algebraic framework that we will employ to prove Theorems 1 and 2: it shows that ***θ*** is a stationary point of 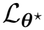 exactly when the ratio function is orthogonal to each partial derivative of *g*_***θ***_.

### Lemma 3

(Score identities). *Let* ***θ***^*⋆*^ *be the true parameter and* ***θ*** *an interior candidate*. T*hen* ***θ*** *is a stationary point of*

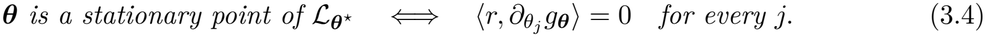

*for every j*. (3.4)

*Proof*. Since log *p*_***θ***_(*x*) = *−* log |Ω| + log *g*_***θ***_(*x*),

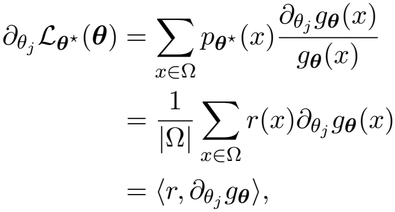

which proves Eq. (3.4).

We will also utilize the following normalization identities.

### Lemma 4

(Normalization identities). *Let* ***θ***^*⋆*^ *be the true parameter and* ***θ*** *an interior candidate*. T*hen*

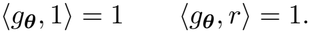

*Proof*. The first identity follows by the computation

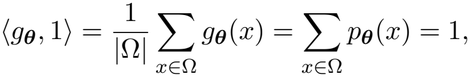

and the second by

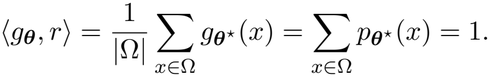

## 4 How the proofs work

The proofs of Theorems 1 and 2 are both organized around the ratio function *r*. Fix an interior stationary point ***θ*** of 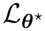. The goal is to show that *r* ≡ 1, as this will imply 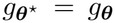 and consequently allow us to deduce that ***θ*** = ***θ***^*⋆*^. The argument has four steps:

i. expand *r* in an orthogonal basis {1, *ψ*_1_, …, *ψ*_*κ*_} of the functions that share the symmetries of *g*_***θ***_ and 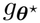:

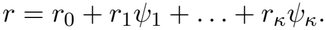
ii. use Lemma 3 to turn the score equations into a homogeneous linear system for the nonconstant coefficients *r*_1_, …, *r*_*κ*_;
iii. use Lemma 4 to determine the constant coefficient *r*_0_;
iv. use 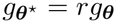 to show that 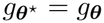, and conclude that ***θ*** = ***θ***^*⋆*^.

For a 2-leaf tree (i.e., a single edge) under CFN or JC, and for the three-leaf CFN star, the score equations force *r* to be constant. Normalization then gives *r* ≡ 1. We begin with these examples to see what changes when we add a fourth leaf or pass from CFN to JC. We present these cases first because they show the main idea most clearly. We then explain what changes for the 3-leaf JC star and the CFN quartet.

### 4.1 2-leaf trees

Consider a single edge with fidelity *θ* ∈ (0, 1) joining two observed leaves, under either CFN or JC. Rooting at leaf 1 gives

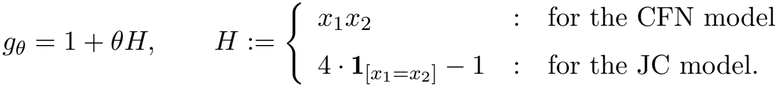

Observe that {1, *H*} is an orthogonal basis for the space of real-valued functions on Ω that are constant on each of the sets {*x* ∈ Ω : *x*_1_ = *x*_2_} and {*x* ∈ Ω : *x*_1_ *≠x*_2_}. Under either model, both *g*_*θ*_ and 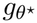 belong to this space, and so does their ratio *r*. Therefore we may write

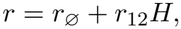

where *r*_∅_, *r*_12_ ∈ ℝ. At a stationary point, the score identity from Lemma 3 implies

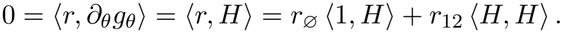

Since ⟨1, *H*⟩ = 0, it follows that *r*_12_ = 0 and hence *r* = *r*_∅_. Moreover, the normalization identities from Lemma 4 imply

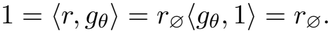

Hence *r* ≡ 1, so 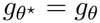 and *θ* = *θ*^*⋆*^.

An alternative proof can also be obtained by differentiating the PLL, which gives

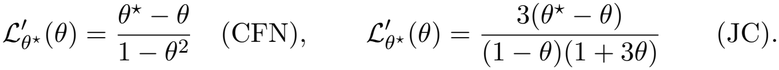

In both cases, 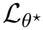 is strictly increasing on (0, *θ*^*⋆*^) and strictly decreasing on (*θ*^*⋆*^, 1). Explicit formulas of this kind are not available in general, and the proofs below do not use them.

### 4.2 3-leaf CFN trees

Consider a 3-leaf tree with leaves 1, 2, 3 under the CFN model, with edge fidelities ***θ*** = (*θ*_1_, *θ*_2_, *θ*_3_) ∈ (0, 1)^3^. Then

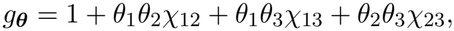

where *χ*_*ij*_(*x*) := *x*_*i*_*x*_*j*_ for *x* ∈ {+1, *−*1}^3^. The functions {1, *χ*_12_, *χ*_13_, *χ*_23_} form an orthonormal basis for the even real-valued functions on Ω = {+1, *−*1}^3^ (the proof is similar to that of Lemma 5 below, but with three leaves rather than four). Now take ***θ***^*⋆*^, ***θ*** ∈ (0, 1)^3^ to be the true and candidate parameters, respectively. Since *r* is even, it admits the expansion

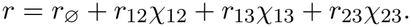

Next we apply Lemma 3: a straightforward computation of 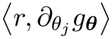 for each *j* ∈ [3] shows that ***θ*** is a stationary point if and only if

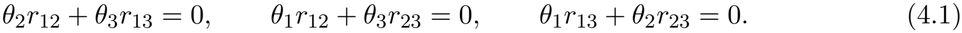

This is a homogeneous linear system in the variables *r*_12_, *r*_13_, *r*_23_. Since the fidelities *θ*_1_, *θ*_2_, *θ*_3_ are nonzero, it is easily checked that Eq. (4.1) implies *r*_12_ = *r*_13_ = *r*_23_ = 0.

Applying the normalization identities from Lemma 4 implies *r*_∅_ = 1, so *r* ≡ 1. It follows that 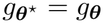 Expanding both sides of this equality gives

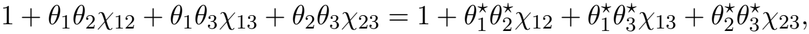

and matching coefficients implies 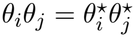 for all *i ≠j*. Therefore, since every fidelity is positive, we have

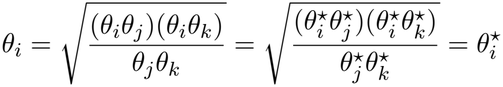

for all distinct *i, j, k* ∈ [3]. Thus ***θ*** = ***θ***^*⋆*^.

### 4.3 Where the difficulty begins: the 3-leaf JC star and the CFN quartet

In the preceding examples, we reached step (iv) already knowing that *r* ≡ 1. However, for 3-leaf JC star trees and 4-leaf CFN quartets, this does not occur and an additional argument is needed.

Consider first what happens if we keep the 3-leaf tree and change the substitution model from CFN to JC. We can see from Eq. (4.1) that under the CFN model, step (ii) gives three independent score equations for the three nonconstant coefficients of *r*, so all three coefficients vanish. Normalization in step (iii) then gives *r* ≡ 1.

When we change the model to JC, an additional pattern of leaf-states becomes possible: all three leaves can have different states. This requires working in a 5-dimensional rather than 4-dimensional vector space (see Section 6.1), and the number of nonconstant coefficients in the expansion of *r* increases from three to four. However, the tree still has only three edge parameters, and hence only three score equations, leaving one coefficient free (see Lemmas 25 and 26). When ***θ*** is an interior stationary point, the score equations and normalization identities no longer force *r* ≡ 1; instead, they imply only that

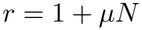

for a single unknown scalar *µ* ∈ ℝ and an explicit function *N* (see Lemma 28).

A similar difficulty arises if we keep the CFN model and add a fourth leaf. On a binary quartet topology, the expansion of *r* has seven nonconstant coefficients (see Eq. (5.10)). The five edges give five independent score equations, leaving two coefficients free (Lemma 12). When ***θ*** is an interior stationary point, the score equations and normalization identities give

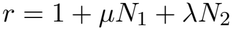

for two unknown scalars *µ, λ* and explicit functions *N*_1_, *N*_2_ (see Lemma 13).

Thus, after normalization, the score equations still leave one coefficient undetermined for the JC star and two for the CFN quartet. As such, additional work is required in step (iv), and it takes the form of a coefficient-matching argument. We expand both 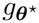 and *g*_***θ***_ in the same basis, and use the identity 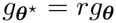 to express the differences between the coefficients of the two expansions in terms of the remaining free coefficients of *r*. In both proofs, we use phylogenetic invariants—polynomial relations that hold for every distribution in the model—to show that these differences vanish (see Section 5.2.4 for CFN and Section 6.3.5 for JC), allowing us to conclude that *r* ≡ 1 and 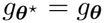. Straightforward calculations then imply that ***θ*** = ***θ***^*⋆*^.

## 5 Stationary point uniqueness for the CFN quartet

The ***Cavender-Farris-Neyman (CFN)*** model [5, 19, 36] is the two-state symmetric Markov substitution model on a tree. We describe it only for the four-leaf tree used here; for the general case see [42, Chapter 8].

Let *T* be the unrooted binary tree shown in Fig. 1, with leaves 1, 2, 3, 4, internal vertices 5, 6, and topology 12 | 34. We denote the vector of all five edge fidelities (shown in Fig. 1) by

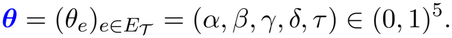

**Figure 1.**
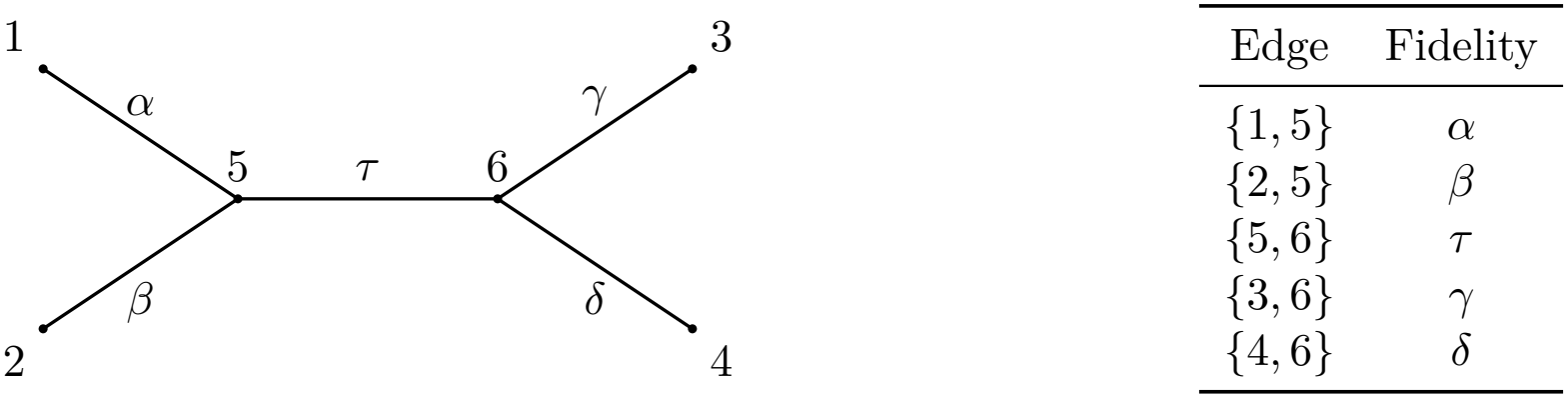
The four-leaf tree *T* with leaves 1, 2, 3, 4, internal vertices 5, 6, and edge fidelities ***θ*** = (*α, β, γ, δ, τ* ) ∈ (0, 1)^5^ assigned as in the table.

Each vertex *v* of *T* is associated with a random variable *X*_*v*_ ∈ {+1, *−*1}, called the ***spin*** of *v*. Root *T* at any vertex *ρ*, and let *X*_*ρ*_ be uniform on {+1, *−*1}. Then for each edge *e* = {*s, t*} directed away from the root, the conditional distribution of *X*_*t*_ given its parent *X*_*s*_ is governed by the ***CFN transition law***, which specifies that

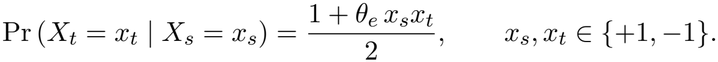

The joint probability mass function of all six vertex spins is

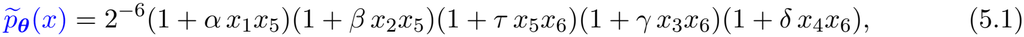

for *x* ∈ {+1, *−*1}^6^. The right-hand side is a product over the edges of *T*, so it does not depend on which vertex was chosen as the root.

As defined in Section 2.2, the vector of leaf spins is *X* := (*X*_1_, *X*_2_, *X*_3_, *X*_4_), which takes values in Ω = {+1, *−*1}^4^. Its joint distribution *p*_***θ***_ is obtained by marginalizing Eq. (5.1) over the hidden spins *x*_5_, *x*_6_ ∈ {+1, *−*1}. Expanding the product and reducing with 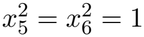, every term that still involves *x*_5_ or *x*_6_ cancels in that sum, leaving

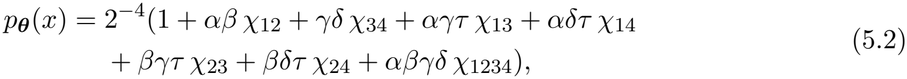

for *x* ∈ Ω, where

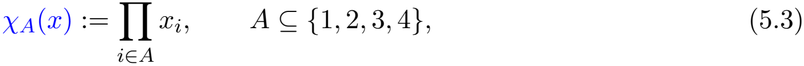

with the convention that the empty product is 1.

### 5.1 The Walsh characters and the Fourier coordinates

We refer to the functions *χ*_*A*_ defined in Eq. (5.3) as ***Walsh characters*** on Ω = {+1, *−*1}^4^. For our analysis of the 4-leaf CFN model, we will work with the discrete Fourier transform using the Walsh characters. Our approach is based on the standard Hadamard framework for group-based phylogenetic models [27, 28]; see also [45, Chapter 15].

We begin by noting that, with respect to the uniform inner product defined in Eq. (3.3), the Walsh characters {*χ*_*A*_ : *A* ⊆ [4]} form an orthonormal basis for the vector space of real-valued functions on Ω (see [38, Section 1.3]). In particular, since *χ*_*A*_*χ*_*B*_ = *χ*_*A*Δ*B*_ for every *A, B* ⊆ [4], we have

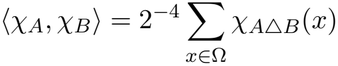

and

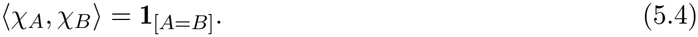

#### Lemma 5

(Orthonormal basis). T*he even Walsh characters*

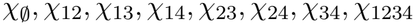

*form an orthonormal basis for the vector space of even real-valued functions on* Ω.

*Proof*. Orthonormality follows by Eq. (5.4). Suppose *f* is an even real-valued function defined on Ω. Since the Walsh characters {*χ*_*A*_}_*A*⊆[4]_ form a basis for real-valued functions on Ω, *f* has the unique expansion

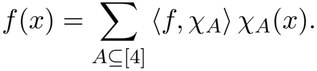

Since *χ*_*A*_(*−x*) = (*−*1)^|*A*|^*χ*_*A*_(*x*), and using the assumption that *f* is even, it follows that

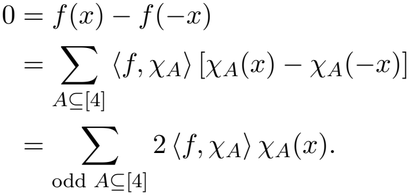

Linear independence therefore implies ⟨*f, χ*_*A*_⟩ = 0 whenever *A* is odd. Thus every even function is a linear combination of the eight even Walsh characters.

By Eq. (5.2), the expansion of *g*_***θ***_ in the Walsh characters is

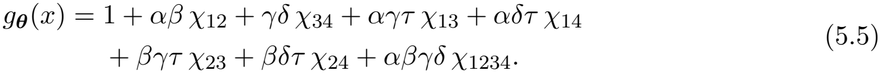

**Remark 6**. *By the assumption that* ***θ*** ∈ (0, 1)^5^, *every factor on the right-hand side of* (5.1) *is positive. Hence* 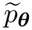 *is always positive, and hence p*_***θ***_ *is as well. It follows that g*_***θ***_(*x*) *>* 0 *for all x* ∈ {+1, *−*1}^4^. *Further, Eq*. (5.5) *shows that g*_***θ***_ *is a sum of even functions, and hence g*_***θ***_(*x*) = *g*_***θ***_(*−x*) *for all x*.

#### Definition 7

(Fourier coordinates). *Define the* ***Fourier coordinates*** (*m*_*A*_)_*A*⊆[4]_ *as*

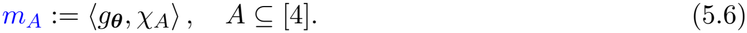

The Fourier coordinates are precisely the coefficients of the Walsh expansion of *g*_***θ***_; inspection of Eq. (5.5) implies the following lemma.

#### Lemma 8

(Path-product formulas). *The Fourier coordinates satisfy the following formulas:*

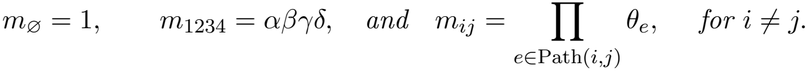

The path-product formulas of Lemma 8 are well-known and hold for trees with more than four leaves; for the general case see the proof of Theorem 8.6.3 in [42].

The Fourier coordinates also satisfy two quadratic polynomial relations, shown in the next lemma.

#### Lemma 9

(Invariants). *For any choice of edge parameters*,

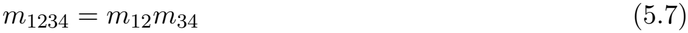

*and*

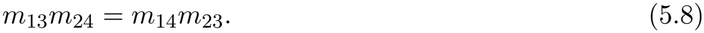

*Proof*. By Lemma 8 both sides of Eq. (5.7) equal *αβγδ*, and both sides of Eq. (5.8) equal *αβγδτ* ^2^. The polynomial relations in Lemma 9 are known in the algebraic statistics literature as *phylogenetic invariants* for the 4-leaf CFN model (see [47]). We will use both in our proof.

### 5.2 Proof of Theorem 1

#### 5.2.1 Setup and notation: candidate *θ* vs. truth *θ*^*⋆*^

Assume that the true edge fidelities for *T* are

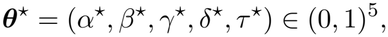

and consider a candidate vector of edge fidelities

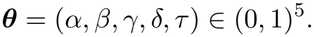

To prove Theorem 1, we will show that if ***θ*** is a stationary point of 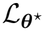, then ***θ*** = ***θ***^*⋆*^.

By Eq. (5.5) and Lemma 8, the rescaled densities for true and candidate parameters are

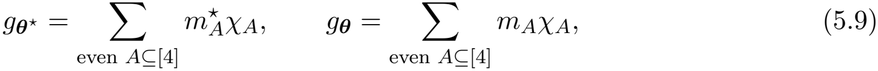

where 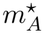 and *m*_*A*_ are the Fourier coordinates for ***θ***^*⋆*^ and ***θ*** respectively. By Lemma 8, for each even subset *E* ⊆ [4], we may express 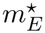 and *m*_*E*_ as products of edge fidelities, which we summarize in Table 1.

**Table 1:** The true and candidate Fourier coordinates 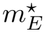 and *m*_*E*_ written as products of edge parameters, for all even subsets *E* ⊆ [4].

| *E* | ∅ | 12 | 34 | 13 | 14 | 23 | 24 | 1234 |
|---|---|---|---|---|---|---|---|---|
| *m*<sup>⋆</sup><sub>*E*</sub> | 1 | *α*<sup>⋆</sup>*β*<sup>⋆</sup> | *γ*<sup>⋆</sup>*δ*<sup>⋆</sup> | *α*<sup>⋆</sup>*γ*<sup>⋆</sup>*τ*<sup>⋆</sup> | *α*<sup>⋆</sup>*δ*<sup>⋆</sup>*τ*<sup>⋆</sup> | *β*<sup>⋆</sup>*γ*<sup>⋆</sup>*τ*<sup>⋆</sup> | *β*<sup>⋆</sup>*δ*<sup>⋆</sup>*τ*<sup>⋆</sup> | *α*<sup>⋆</sup>*β*<sup>⋆</sup>*γ*<sup>⋆</sup>*δ*<sup>⋆</sup> |
| *m*<sub>*E*</sub> | 1 | *αβ* | *γδ* | *αγτ* | *αδτ* | *βγτ* | *βδτ* | *αβγδ* |

#### 5.2.2 The ratio function and score equations

The ratio function *r* defined in Eq. (3.2) will be a central object in our analysis. We begin by noting that *r* is well-defined since *g*_***θ***_(*x*) *>* 0 by Remark 6. Moreover, that remark also shows that both *g*_***θ***_ and 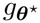are even, so *r* is even as well. Therefore by Lemma 5, *r* admits the following unique expansion in even Walsh characters:

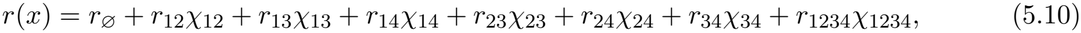

where *r*_*A*_ := *(r, x*_*A*_).

In the next lemma, we apply Lemma 3 and, by writing out the orthogonality conditions, obtain a homogeneous linear system in the seven variables *r*_12_, *r*_34_, *r*_13_, *r*_14_, *r*_23_, *r*_24_, *r*_1234_.

##### Lemma 10

(Score equations). *A parameter* ***θ*** ∈ (0, 1)^5^ *is a stationary point of* 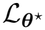 *if and only if*

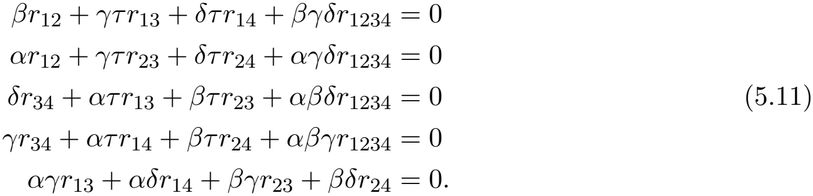

*Proof*. By Lemma 3, ***θ*** is a stationary point of 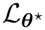 if and only if

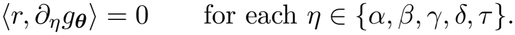

Differentiating Eq. (5.5) with respect to *α* gives

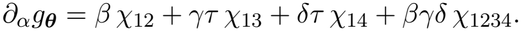

By linearity of the inner product,

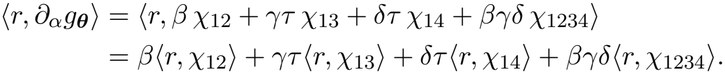

Since *r*_*A*_ = *⟨r, χ*_*A*_*⟩*,

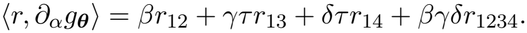

Thus the score equation ⟨*r, ∂*_*α*_*g*_***θ***_⟩ = 0 is precisely the first equation of Eq. (5.11). Similar calculations with *β, γ, δ, τ* give the remaining four equations, respectively.

**Remark 11**. T*he coefficient r*_∅_ *does not appear in Eq*. (5.11), *which constrains only the coefficients r*_12_, *r*_34_, *r*_13_, *r*_14_, *r*_23_, *r*_24_, *and r*_1234_. *We determine r*_∅_ *separately in Lemma 13*.

Equation (5.11) is a homogeneous linear system with 5 equations and 7 unknowns:

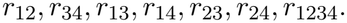

The next lemma determines its solution space exactly.

##### Lemma 12

(Solution space of the score equations). *For all* ***θ*** ∈ (0, 1)^5^, *the solution space of Eq*. (5.11) *is* 2*-dimensional, with the parametrization*

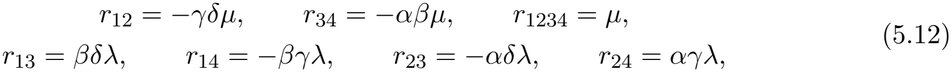

*where* (*µ, λ*) ∈ ℝ^2^.

*Proof*. In the column order (*r*_12_, *r*_34_, *r*_13_, *r*_14_, *r*_23_, *r*_24_, *r*_1234_), the coefficient matrix of Eq. (5.11) is

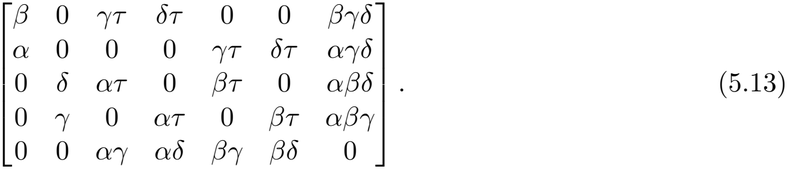

This has the following reduced row echelon form (see Appendix A for details):

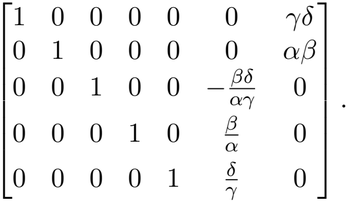

Therefore (*r*_12_, *r*_34_, *r*_13_, *r*_14_, *r*_23_, *r*_24_, *r*_1234_) is a solution to Eq. (5.11) if and only if

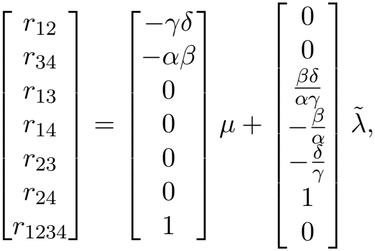

for some constants 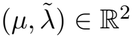. Since *α, γ >* 0, we may set 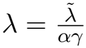, which gives Eq. (5.12). Since the two column vectors on the right-hand side are linearly independent, the solution space has dimension 2, as claimed.

#### 5.2.3 Coefficient matching

As noted in Remark 11, the score equations leave the value of the coefficient *r*_∅_ undetermined. In the next lemma, we will use the normalization identities from Lemma 4 to constrain *r*_∅_, allowing us to express *r* in terms of the two unknown quantities *µ* and *λ* and the following two explicit functions:

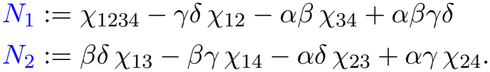

##### Lemma 13.

*If* ***θ*** ∈ (0, 1)^5^ *is a stationary point of* 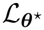 *then*

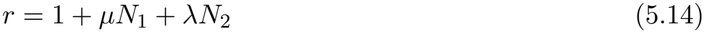

*for some µ, λ* ∈ ℝ. *In particular, since* 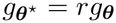, *this gives*

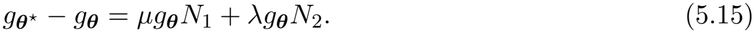

*Proof*. Let 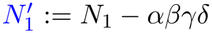 . If ***θ*** is a stationary point of 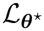 then the score equations shown in Eq. (5.11) are satisfied, and Lemma 12 implies that

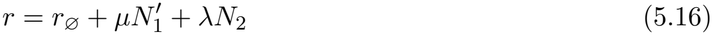

for some *µ, λ* ∈ ℝ. Multiplying both sides by *g*_***θ***_ gives

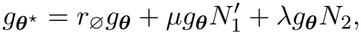

and taking the inner product of both sides with *χ*_∅_ ≡ 1 yields

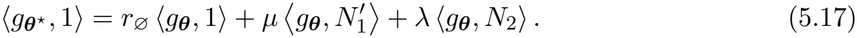

By Lemma 4,

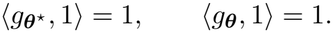

Moreover, by Eq. (5.5) and the definitions of 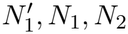, it is easily checked that

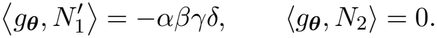

Substituting these into Eq. (5.17) gives

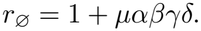

Substituting this back into Eq. (5.16) gives Eq. (5.14).

Finally, substituting Eq. (5.14) into the identity 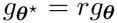 gives Eq. (5.15).

In the remainder of this section, we will apply a coefficient-matching argument to both sides of Eq. (5.15). The key idea is that since the left- and right-hand sides of Eq. (5.15) are equal, the coefficients in their Walsh expansions must agree. In the next lemma, we compute the Walsh expansion of the right-hand side.

Let

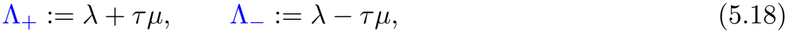

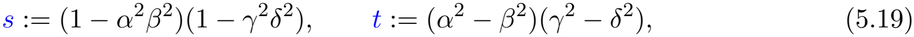

and let

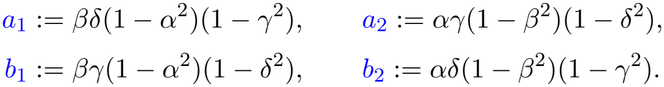

##### Lemma 14.

*For any* ***θ*** ∈ (0, 1)^5^,

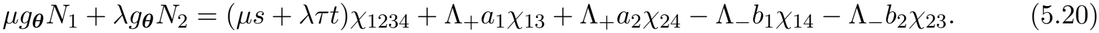

*Proof*. First observe that we may write

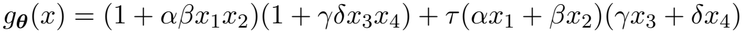

and

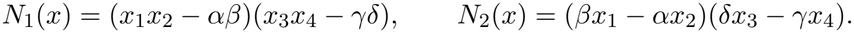

Using only that 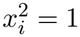 for each *i*, we obtain

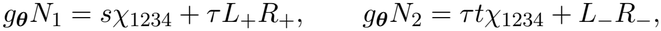

where

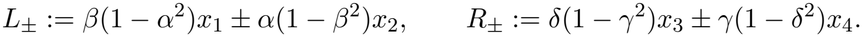

Therefore,

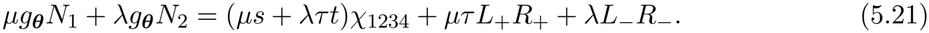

Next observe that

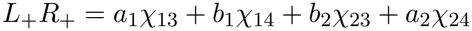

and

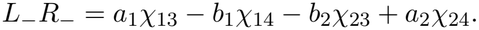

Plugging these into Eq. (5.21) and simplifying gives Eq. (5.20).

##### Lemma 15

(Coefficient matching). *If* ***θ*** ∈ (0, 1)^5^ *is a stationary point of* 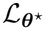, *then*

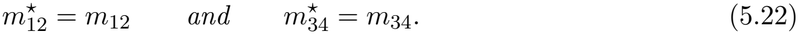

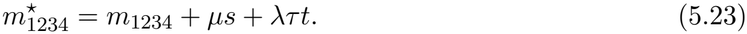

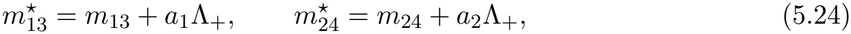

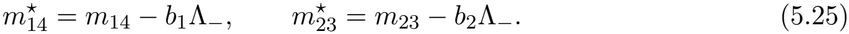

*Proof*. Since ***θ*** ∈ (0, 1)^5^ is a stationary point of 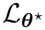, Eq. (5.15) gives

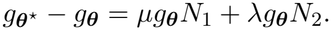

Let *E* ⊆ [4] be even. Taking the inner product of both sides with *χ*_*E*_ gives

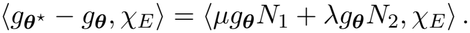

By Eq. (5.9), the left-hand side is 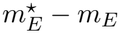, i.e., the difference between true and candidate Fourier coordinates. Together with Eq. (5.20), this implies

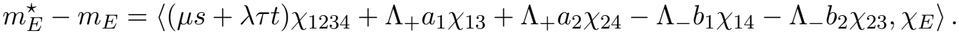

Since the Walsh characters are orthonormal by Lemma 5, letting *E* range over each of the nonempty even subsets of [4] gives Eqs. (5.22) to (5.25).

#### 5.2.4 Sign analysis of Λ_+_ and Λ_−_

In this section we will leverage the two phylogenetic invariants from Lemma 9 to show that Λ_+_ and Λ_−_ must both vanish. We begin with an elementary numerical inequality.

##### Lemma 16.

*For any* ***θ*** ∈ (0, 1)^5^, *the quantities s − τ* ^2^*t and s* + *τ* ^2^*t are both positive*.

*Proof*. Let *u, v* ∈ (0, 1). Then

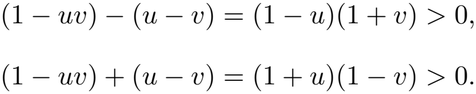

Therefore,

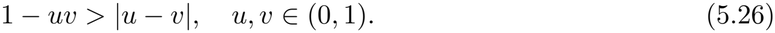

Since ***θ*** ∈ (0, 1)^5^, we have *α*^2^, *β*^2^, *γ*^2^, *δ*^2^, *τ* ^2^ ∈ (0, 1). Therefore using Eq. (5.26),

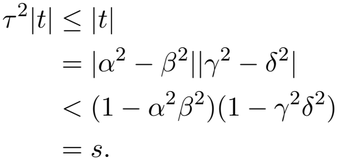

In our next lemma, we utilize the phylogenetic invariant in Eq. (5.7) together with Lemma 16 to show that Λ_+_ and Λ_−_ must have the same sign, or both vanish.

##### Lemma 17

(Same-sign constraint). *Assume* ***θ*** ∈ (0, 1)^5^ *is a stationary point of* 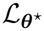 . T*hen* Λ_+_ *and* Λ_−_ *either have the same sign, or both vanish*.

*Proof*. By Eq. (5.7) and Eq. (5.22),

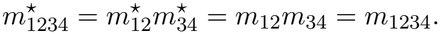

Therefore Eq. (5.23) reduces to

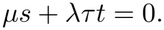

Multiplying both sides by 2*τ >* 0 gives

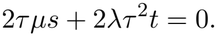

Since Λ_+_ *−* Λ_−_ = 2*τµ* and Λ_+_ + Λ_−_ = 2*λ*, this gives

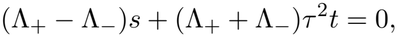

or equivalently

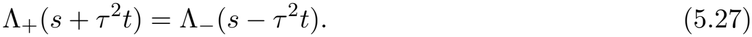

By Lemma 16, *s* + *τ* ^2^*t* and *s − τ* ^2^*t* are both positive, so Eq. (5.27) forces Λ_−_ and Λ_+_ to either have the same sign or both vanish.

In our final lemma, we show that the phylogenetic invariant in Eq. (5.8) forces Λ_+_ and Λ_−_ to have opposite signs, which together with Lemma 17 will imply that Λ_+_ = Λ_−_ = 0.

##### Lemma 18

(Opposite-sign constraint). *If* ***θ*** ∈ (0, 1)^5^ *is a stationary point of* 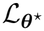, *then* Λ_+_ *and* Λ_−_ *do not have the same sign*.

*Proof*. By Eq. (5.8)

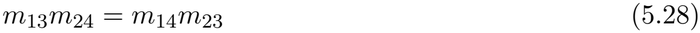

and

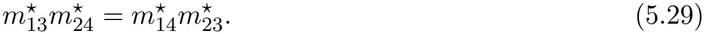

There are two cases:

*Case 1*. Suppose that Λ_+_, Λ_−_ *>* 0. Since *a*_1_, *a*_2_, *b*_1_, *b*_2_ *>* 0, Eqs. (5.24) and (5.25) imply that

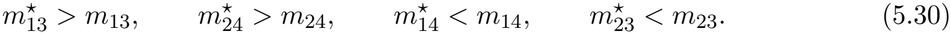

By Lemma 8, all these Fourier coordinates are positive due to the assumptions ***θ, θ***^*⋆*^ ∈ (0, 1)^5^. Therefore, using Eq. (5.28), we have

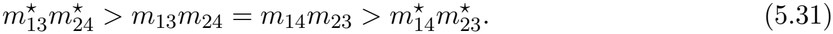

However, this contradicts Eq. (5.29).

*Case 2*. Suppose Λ_+_, Λ_−_ *<* 0. Then the same argument applies as in Case 1, but with all inequalities in Eqs. (5.30) and (5.31) reversed.

#### 5.2.5 Conclusion of the CFN quartet proof

We can now complete the proof of Theorem 1.

*Proof of Theorem 1*. Let ***θ*** ∈ (0, 1)^5^ be a stationary point of 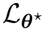 . Define Λ_+_ and Λ_−_ as in Eq. (5.18). By Lemmas 17 and 18, Λ_+_ = Λ_−_ = 0. Therefore Lemma 15 implies

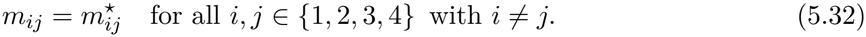

Since *α, β, γ, δ, τ >* 0, the formulas from Table 1 imply

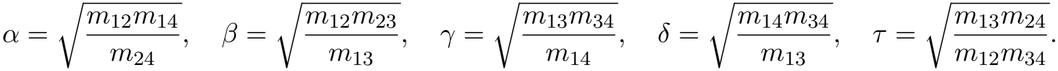

Since *α*^*⋆*^, *β*^*⋆*^, *γ*^*⋆*^, *δ*^*⋆*^, *τ*^*⋆*^ *>* 0, the same formulas hold with every moment and parameter starred. Therefore

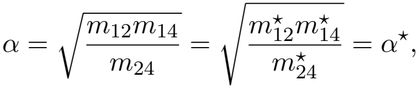

and similarly for *β, γ, δ, τ* . Hence ***θ*** = ***θ***^*⋆*^.

## 6 Stationary point uniqueness for 3-leaf JC star trees

The ***Jukes-Cantor (JC)*** model [31] is the four-state symmetric Markov substitution model with state space {`A`, `C`, `G`, `T`}, in which substitutions between distinct nucleotides occur at equal rates. We consider the case of the star tree *T* with leaves 1, 2, 3 and internal vertex 4 shown in Fig. 2, with edge fidelities

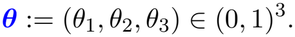

With rows and columns ordered as `A`, `C`, `G`, `T`, the transition matrix on edge *i* is

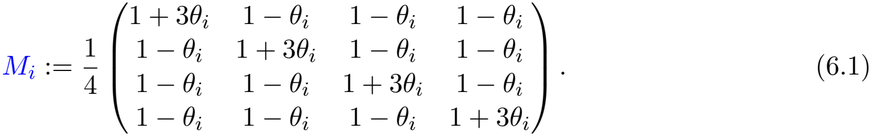

**Figure 2.**
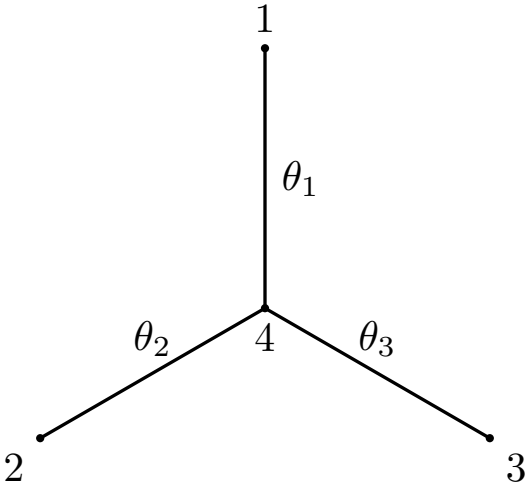
The 3-leaf star *T* with edge fidelities ***θ*** = (*θ*_1_, *θ*_2_, *θ*_3_).

Thus the probability of retaining the parent state is (1 + 3*θ*_*i*_)/4, and the probability of changing to any specified different state is (1 *− θ*_*i*_)/4.

Associate a state *X*_*v*_ ∈ {`A`, `C`, `G`, `T`} with each vertex *v*. Root the tree at vertex 4, and let *X*_4_ be uniform on the four states. Conditional on *X*_4_, the leaf states are independent, with transition law

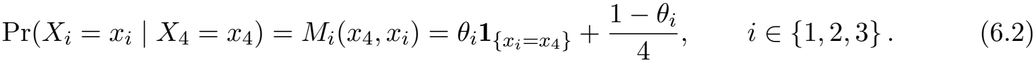

We adopt the notation from Section 2.2 and Section 3: the leaf-state vector is *X* = (*X*_1_, *X*_2_, *X*_3_) which takes values in Ω = {`A`, `C`, `G`, `T`}^3^. It has joint probability mass function *p*_***θ***_ and rescaled density *g*_***θ***_ = 4^3^*p*_***θ***_.

For each *x* ∈ Ω, averaging over the root state gives

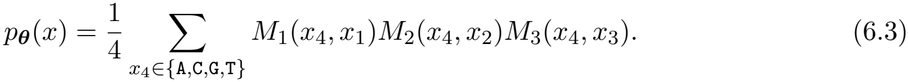

The factor 1/4 is the root-state probability; the product follows from conditional independence.

**Remark 19** (Positivity of *g*_***θ***_). *Every entry of Eq*. (6.1) *is positive for θ*_*i*_ ∈ (0, 1). *Hence every summand in Eq*. (6.3) *is positive, so p*_***θ***_(*x*) *>* 0 *and g*_***θ***_(*x*) *>* 0 *for every x* ∈ Ω.

### 6.1 Equality classes and two relevant bases

We partition the sample space Ω into five ***equality classes***:

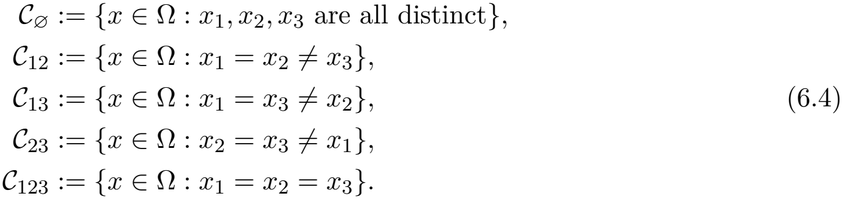

Their respective sizes are 24, 12, 12, 12 and 4. Throughout this section, we will use the index set

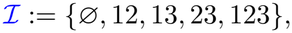

where *ij* abbreviates {*i, j*}, and 123 abbreviates {1, 2, 3}.

We will work with functions in the vector space

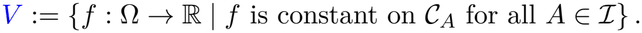

Next we introduce two bases for this vector space.

#### 6.1.1 The *L*-basis

Define the *L****-functions*** by

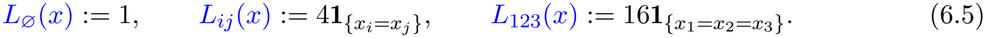

The subscript records the equality forced by the corresponding function; ∅ indicates that no equality is forced. The values of these functions are shown in Table 2.

**Table 2:** Values of the *L*-functions on the equality classes.

| Class | 𝒞<sub>∅</sub> | 𝒞<sub>12</sub> | 𝒞<sub>13</sub> | 𝒞<sub>23</sub> | 𝒞<sub>123</sub> |
|---|---|---|---|---|---|
| *L*<sub>∅</sub> | 1 | 1 | 1 | 1 | 1 |
| *L*<sub>12</sub> | 0 | 4 | 0 | 0 | 4 |
| *L*<sub>13</sub> | 0 | 0 | 4 | 0 | 4 |
| *L*<sub>23</sub> | 0 | 0 | 0 | 4 | 4 |
| *L*<sub>123</sub> | 0 | 0 | 0 | 0 | 16 |

##### Lemma 20

(*L*-basis). *The functions L*_∅_, *L*_12_, *L*_13_, *L*_23_, *L*_123_ *form a basis for V* .

*Proof*. Suppose that a linear combination of the five functions is zero. Evaluation on *C*_∅_ first shows that the coefficient of *L*_∅_ is zero. With that coefficient zero, evaluation on *C*_12_, *C*_13_, and *C*_23_ shows, respectively, that the coefficients of *L*_12_, *L*_13_, and *L*_23_ are zero. Evaluation on *C*_123_ then shows that the coefficient of *L*_123_ is zero. Thus the five functions are linearly independent. The space of functions constant on five classes has dimension five, so they form a basis.

#### 6.1.2 The *P* -basis

Next we construct an orthogonal basis. Define the *P* ***-functions*** by

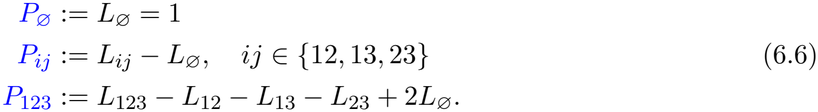

Writing *P*_*ij*_ and *P*_123_ as step functions, we have

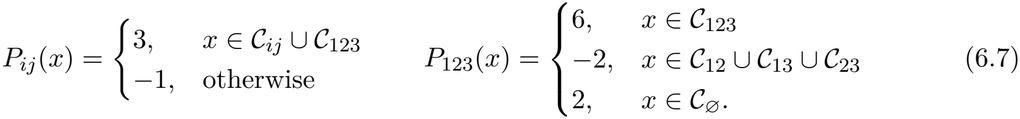

The *L*- and *P* -functions satisfy the following change-of-basis relations:

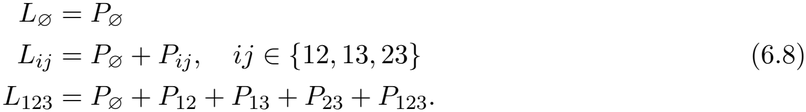

##### Lemma 21

(Orthogonal *P* -basis). *The functions P*_∅_, *P*_12_, *P*_13_, *P*_23_, *P*_123_ *form an orthogonal basis for V* . *Moreover*,

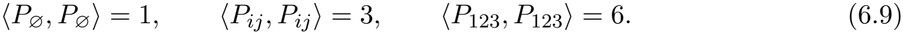

*Proof*. We first average a nonconstant *P* -function over one leaf state. Fix *x*_2_, *x*_3_ ∈ {`A`, `C`, `G`, `T`} and sum over the four possible values of *x*_1_. From Eq. (6.7),

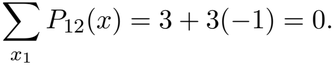

For *P*_123_ there are two cases. If *x*_2_ = *x*_3_, one value of *x*_1_ makes all three states equal and the other three do not; hence

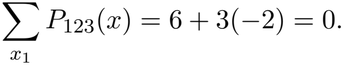

If *x*_2_ *≠x*_3_, two values of *x*_1_ produce exactly one equal pair and the other two produce three distinct states; hence

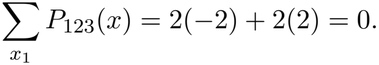

Permuting the leaves in these calculations shows that, for *A* ∈ {12, 13, 23, 123} and *i ∈ A*, ∑_*xᵢ*_ *P*_*A*_(*x*) = 0 (6.10)

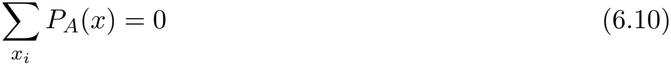

when the other two leaf states are fixed.

Now let *A, B ∈ I* be distinct. If *A \ B* is nonempty, choose *i ∈ A \ B*. The function *P*_*B*_ does not depend on *x*_*i*_, so Eq. (6.10) gives

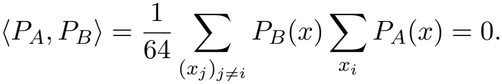

If *A \ B* is empty, then *B \ A* is nonempty, and the same argument applies after interchanging *A* and *B*. Thus the five functions are pairwise orthogonal. Since they belong to a five-dimensional space, they form a basis.

Finally, the step values in Eq. (6.7) and the class sizes listed immediately after Eq. (6.4) give

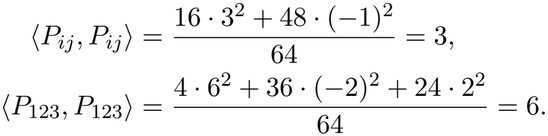

Also *P*_∅_ ≡ 1, so ⟨*P*_∅_, *P*_∅_⟩ = 1.

### 6.2 Two expansions of the leaf law

#### 6.2.1 The cluster-weight expansion

The transition law in Eq. (6.2) may be interpreted as a probabilistic mixture model, as we now describe. First define independent random variables

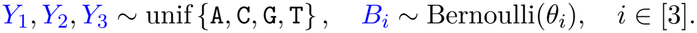

Let *X*_4_ *∼* unif {`A`, `C`, `G`, `T`} be the root state, drawn independently, and define

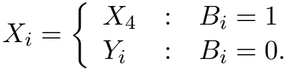

Then for any *x*_*i*_, *x*_4_ ∈ {`A`, `C`, `G`, `T`},

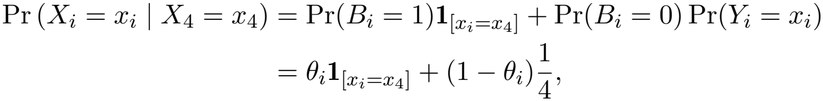

which is precisely Eq. (6.2). So this construction generates the JC law on the 3-leaf star tree. For a more general treatment of this interpretation of the JC model, see the discussion of random-cluster models in Matsen et al. [34, Section 2.1] and Casanellas and Steel [3, Section 2.3]. Let *E*_∅_ = [*B*_1_ + *B*_2_ + *B*_3_ *≤* 1], *E*_12_ = [*B*_1_ = *B*_2_ = 1, *B*_3_ = 0], *E*_13_ = [*B*_1_ = *B*_3_ = 1, *B*_2_ = 0], *E*_23_ = [*B*_2_ = *B*_3_ = 1, *B*_1_ = 0], and *E*_123_ = [*B*_1_ = *B*_2_ = *B*_3_ = 1]. Define

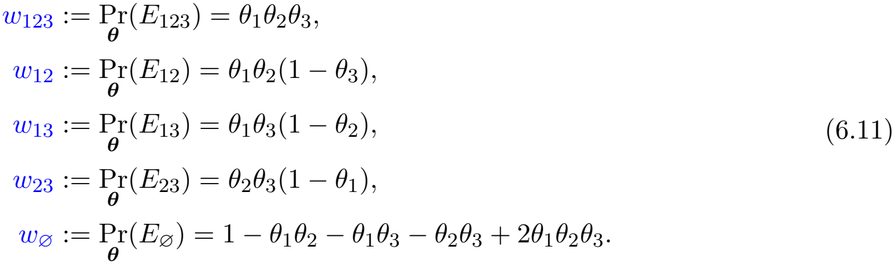

We refer to *w*_∅_, *w*_12_, *w*_13_, *w*_23_, *w*_123_ as ***cluster weights***: *w*_*ij*_ is the probability that leaves *i* and *j* form a cluster and the third leaf is a singleton, *w*_123_ is the probability that all three leaves form one cluster, and *w*_∅_ is the probability that all three are singletons.

Since *E*_∅_, *E*_12_, *E*_13_, *E*_23_, *E*_123_ partition the sample space, their probabilities sum to one:

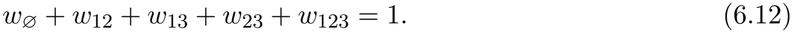

The next lemma relates the edge parameters *θ*_1_, *θ*_2_, *θ*_3_ and the probabilities *w*_12_, *w*_13_, *w*_23_, *w*_123_.

##### Lemma 22.

*For all* ***θ*** ∈ (0, 1)^3^,

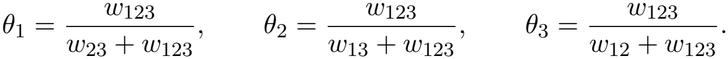

*Proof*. Apply the formulas from Eq. (6.11).

##### Lemma 23

(*L*-basis expansion of *g*_***θ***_). *For every* ***θ*** ∈ (0, 1)^3^,

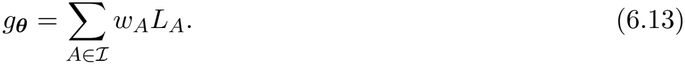

*In particular, this shows that g*_***θ***_ *∈ V* . *Moreover, w*_∅_, *w*_12_, *w*_13_, *w*_23_, *w*_123_ *>* 0.

*Proof*. The claim that *w*_∅_, *w*_12_, *w*_13_, *w*_23_, *w*_123_ *>* 0 follows immediately from the formulas in Eq. (6.11), since ***θ*** ∈ (0, 1)^3^. To show Eq. (6.13), observe that for each *A ∈ I*, the conditional distribution of *X* = (*X*_1_, *X*_2_, *X*_3_) given *E*_*A*_ is

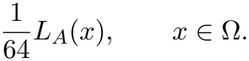

Moreover, the events *E*_∅_, *E*_12_, *E*_13_, *E*_23_, *E*_123_ partition the sample space. Therefore by the law of total probability,

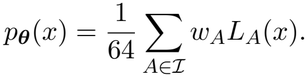

Multiplying by 64 proves Eq. (6.13).

#### 6.2.2 The Fourier expansion

We use the standard ***Fourier coordinates*** for the three-leaf JC model [47], which we denote by

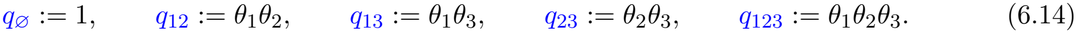

The next lemma gives the Fourier expansion of *g*_***θ***_.

##### Lemma 24

(Fourier expansion of *g*_***θ***_). *For every* ***θ*** ∈ (0, 1)^3^,

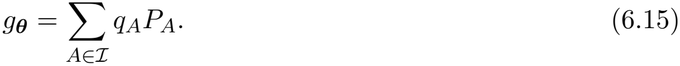

*Proof*. Using the formulas in Eq. (6.8), we may write Eq. (6.13) as

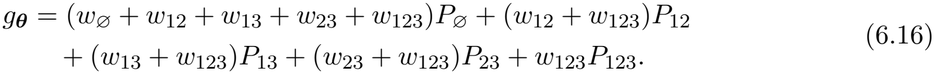

By Eq. (6.12), the sum in the first pair of parentheses is 1. By Eqs. (6.11) and (6.14),

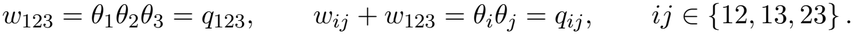

Hence the coefficients of Eq. (6.16) are precisely those of Eq. (6.15).

### 6.3 Proof of Theorem 2

#### 6.3.1 Setup and notation: candidate *θ* vs. truth *θ*^*⋆*^

Assume that the true edge fidelities for *T* are

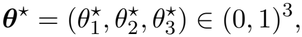

and consider a candidate vector of edge fidelities

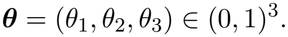

To prove Theorem 2, we will show that if ***θ*** is a stationary point of 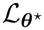, then ***θ*** = ***θ***^*⋆*^. By Lemma 24, the respective rescaled densities are

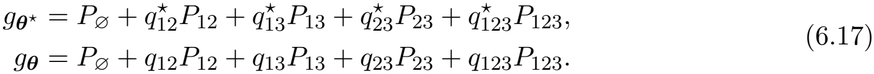

Here starred symbols denote quantities evaluated at ***θ***^*⋆*^, and unstarred symbols denote quantities evaluated at ***θ***. The same convention applies to the cluster weights *w*_∅_, *w*_12_, *w*_13_, *w*_23_, *w*_123_.

#### 6.3.2 The ratio function and score equations

Since *g*_***θ***_(*x*) *>* 0 by Remark 19, the ratio function 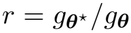 defined in Section 3 is well-defined. Moreover, by Lemma 23, the functions 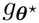 and *g*_***θ***_ are both constant on each equality class defined in Eq. (6.4), and therefore so is *r*. Therefore, by Lemma 21, it has the unique expansion

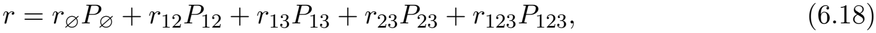

where

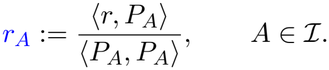

##### Lemma 25

(Score equations). *A parameter* ***θ*** ∈ (0, 1)^3^ *is a stationary point of* 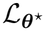 *if and only if*

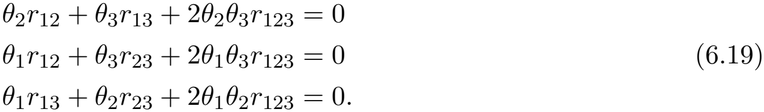

*Proof*. By Lemma 3, ***θ*** is a stationary point if and only if

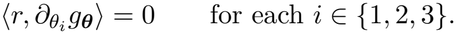

By Lemma 24 and Eq. (6.14) we have

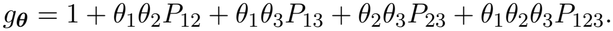

Differentiating with respect to *θ*_1_ gives

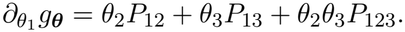

By linearity of the inner product,

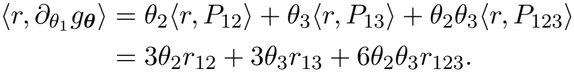

Dividing by 3 gives the first equation of (6.19). The remaining two are obtained in the same way using the derivatives

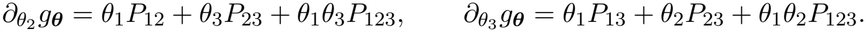

In the next lemma we show that the score equations in Eq. (6.19) constrain the nonconstant coefficients *r*_12_, *r*_13_, *r*_23_, and *r*_123_ to lie on a line.

##### Lemma 26

(Kernel of the score system). *For* ***θ*** ∈ (0, 1)^3^, *the solution space of* (6.19) *is* 1*-dimensional, with the parametrization*

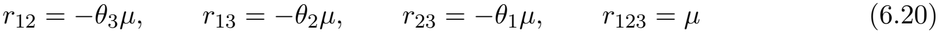

*for some µ* ∈ ℝ.

*Proof*. In the column order (*r*_12_, *r*_13_, *r*_23_, *r*_123_), the coefficient matrix of Eq. (6.19) is

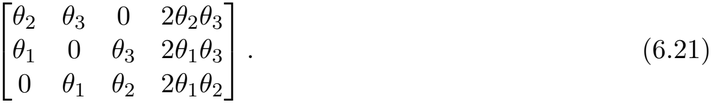

Since *θ*_1_, *θ*_2_, *θ*_3_ *>* 0, its reduced row echelon form is

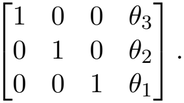

Therefore the solutions are exactly

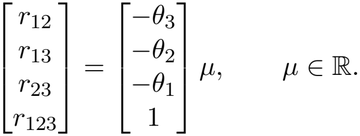

This gives Eq. (6.20). Since the column vector on the right-hand side is nonzero, the nullspace has dimension 1, as claimed.

#### 6.3.3 The constant coefficient *r*_∅_

The solution to the score system given in Lemma 26 does not constrain the constant coefficient *r*_∅_. In the next lemma, we apply Lemma 4 to obtain an expression for *r*_∅_.

##### Lemma 27.

*If* ***θ*** ∈ (0, 1)^3^ *is a stationary point of* 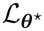, *then*

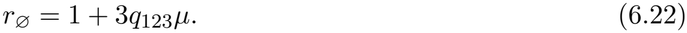

*Proof*. By Lemma 4, ⟨*g*_***θ***_, *r*⟩ = 1. Therefore, using the expansions of *g*_***θ***_ and *r* from Lemma 24 and Eq. (6.18), we have

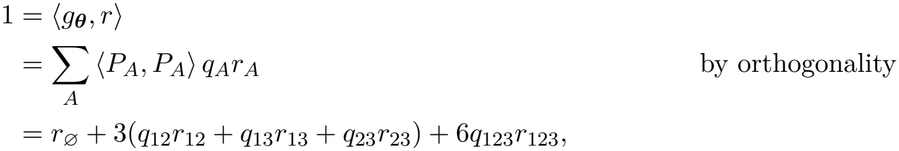

where we used Eq. (6.9) in the last equality. Since ***θ*** ∈ (0, 1)^3^ is a stationary point of 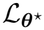, Lemma 25 implies Eq. (6.19) is satisfied, and therefore by Lemma 26, the formulas for *r*_12_, *r*_13_, *r*_23_, *r*_123_ in Eq. (6.20) hold. Making these substitutions gives

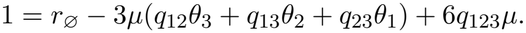

Since *q*_12_*θ*_3_ = *q*_13_*θ*_2_ = *q*_23_*θ*_1_ = *q*_123_, this proves Eq. (6.22).

In the next lemma, we use Lemmas 26 and 27 to find an expression for the ratio function *r* in terms of the function

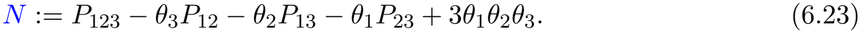

##### Lemma 28.

*If* ***θ*** ∈ (0, 1)^3^ *is a stationary point of* 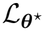, *then*

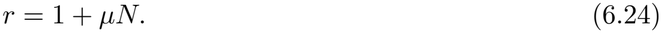

*Proof*. By stationarity, Eq. (6.22) implies *r*_∅_ = 1 + 3*q*_123_*µ*. Substituting this and the formulas from Eq. (6.20) into Eq. (6.18) gives Eq. (6.24).

Equation (6.24) sets up the remainder of the proof: we will show that *µ* = 0, so that *r* ≡ 1 and hence 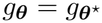, and it will follow that ***θ*** = ***θ***^*⋆*^. To do this, we will work in the *L*-basis.

#### 6.3.4 Coefficient matching in the *L*-basis

Define

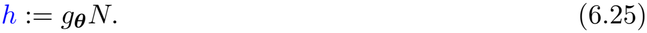

Because *h* is constant on the equality classes, the *L*-basis gives unique coefficients *α*_*A*_ such that

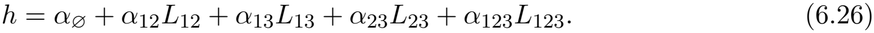

Write 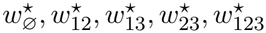 for the cluster weights of Eq. (6.11) evaluated at ***θ***^*⋆*^. The following is the coefficient-matching step.

##### Lemma 29

(Coefficient matching). *If* ***θ*** ∈ (0, 1)^3^ *is a stationary point of* 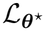, *then*

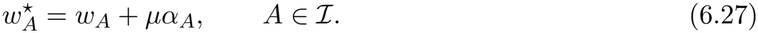

*Proof*. We begin by expanding both sides of the identity 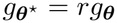 in the *L*-basis. For the left-hand side, applying Eq. (6.13) with the true parameter ***θ***^*⋆*^ gives

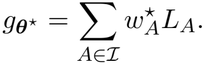

On the other hand, by Lemma 28, stationarity of ***θ*** ∈ (0, 1)^3^ implies *r* = 1 + *µN* . Using this together with Eqs. (6.13) and (6.26) gives

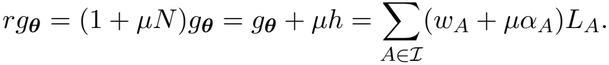

Since the *L*-functions are linearly independent due to Lemma 20, the equality 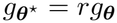 together with the two expansions above implies Eq. (6.27).

Equation (6.27) describes how the cluster weights can differ under the true and candidate parameters. In the next two lemmas, we determine the signs of the five coefficients *α*_∅_, *α*_12_, *α*_13_, *α*_23_ and *α*_123_.

##### Lemma 30.

*For every* ***θ*** ∈ (0, 1)^3^, *h*(*x*) *is positive whenever x ∈ C*_∅_ ∪ *C*_123_ *and negative whenever x ∈ C*_12_ ∪ *C*_13_ ∪ *C*_23_.

*Proof*. We first evaluate *N* (*x*) on the five equality classes. By Eqs. (6.7) and (6.23), we have

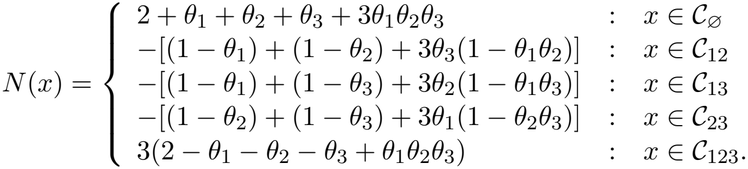

Since ***θ*** ∈ (0, 1)^3^, it is clear that *N* (*x*) *>* 0 whenever *x ∈ C*_∅_ and *N* (*x*) *<* 0 whenever *x ∈ C*_12_∪*C*_13_∪*C*_23_. Finally, if *x ∈ C*_123_ then

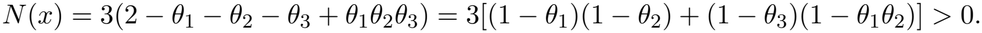

Thus *N* is positive on *C*_∅_ and *C*_123_, and negative on *C*_12_, *C*_13_, and *C*_23_. Since *h* = *g*_***θ***_*N*, and since *g*_***θ***_ *>* 0 (by Remark 19), this proves the lemma.

##### Lemma 31.

*For every* ***θ*** ∈ (0, 1)^3^, *it holds that*

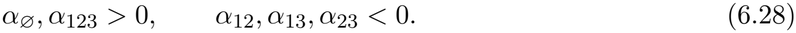

*Proof*. We will use Lemma 30 together with the expansion in Eq. (6.26) to prove Eq. (6.28).

We begin by showing that *α*_∅_ *>* 0. Choose any *x ∈ C*_∅_. Then *L*_*A*_(*x*) = 0 for all *A ≠*∅. Hence Eq. (6.26) implies *h*(*x*) = *α*_∅_. Moreover, *h*(*x*) *>* 0 by Lemma 30. Hence *α*_∅_ *>* 0.

Next we show that *α*_12_ *<* 0. Choose any *x ∈ C*_12_. Then

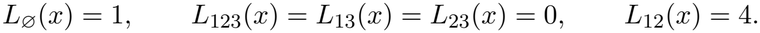

Therefore Eq. (6.26) implies

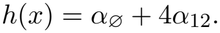

Since *h*(*x*) *<* 0 by Lemma 30,

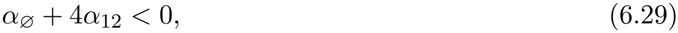

which implies *α*_12_ *<* 0 since *α*_∅_ *>* 0.

The same argument applied on *C*_13_ and *C*_23_ gives *α*_13_ *<* 0 and *α*_23_ *<* 0, respectively. Finally, to show that *α*_123_ *>* 0, pick any *x ∈ C*_123_. Then

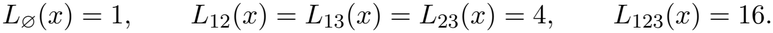

Therefore by Eq. (6.26),

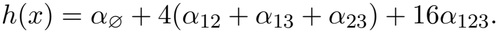

By Lemma 30, *h*(*x*) *>* 0. Using Eq. (6.29), and *α*_13_, *α*_23_ *<* 0, the right-hand side of the above equation takes the form

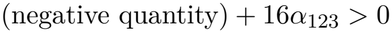

which implies *α*_123_ *>* 0, as required.

#### 6.3.5 Proof that *µ* = 0

It remains to show that the free coefficient *µ* is zero. For this we will use the JC invariant

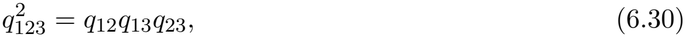

which follows immediately from the definitions in Eq. (6.14). The next lemma expresses the JC invariant in terms of the cluster weights.

##### Lemma 32

(JC invariant in the cluster weights). *For every* ***θ*** ∈ (0, 1)^3^, *the weights in Eq*. (6.11) *satisfy*

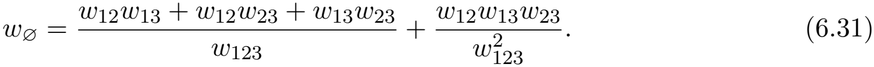

*Proof*. By Eqs. (6.11) and (6.14),

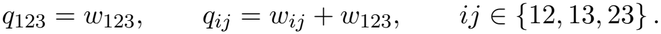

Substituting into Eq. (6.30) gives

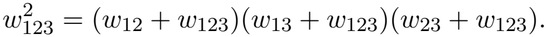

Lemma 23 implies *w*_123_^2^ *>* 0, so we may divide by *w*_123_^2^ and expand to obtain

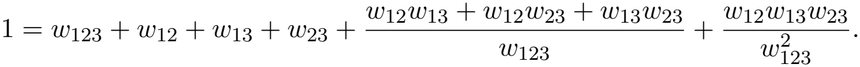

By Eq. (6.12), the first four terms on the right sum to 1 *− w*_∅_. Rearranging gives Eq. (6.31).

##### Lemma 33.

*If* ***θ*** ∈ (0, 1)^3^ *is a stationary point of* 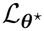, *then µ* = 0. *Proof*. We consider the two cases *µ >* 0 and *µ <* 0 separately.

*Case 1.* Suppose *µ >* 0. Then Lemmas 29 and 31 imply

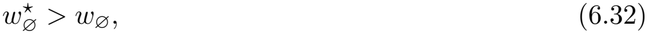

and

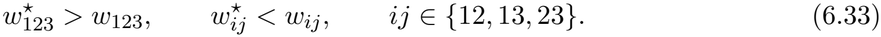

Since ***θ, θ***^*⋆*^ ∈ (0, 1)^3^, Lemma 32 applies to both sets of weights. Therefore, using Eq. (6.31) together with positivity of the cluster weights established in Lemma 23, we have

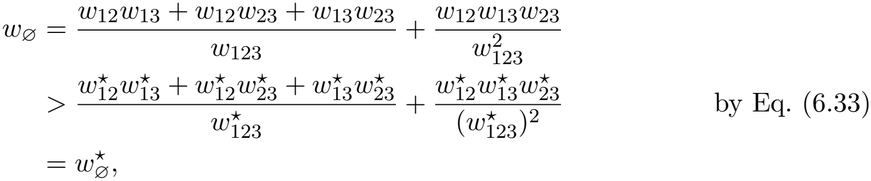

but this contradicts Eq. (6.32).

*Case 2*. Suppose that *µ <* 0. Then the same argument as in Case 1, with the direction of all inequalities reversed, again yields a contradiction. Hence *µ* = 0.

#### 6.3.6 Conclusion of the JC star proof

*Proof of Theorem 2*. By Eq. (2.2), ***θ***^*⋆*^ is an interior maximizer of the smooth function 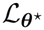, so it is a stationary point. Conversely, let ***θ*** ∈ (0, 1)^3^ be any stationary point of 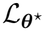 . By Lemma 33, *µ* = 0. Thus Lemma 29 gives

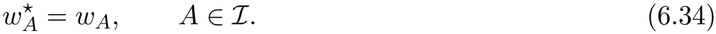

Since ***θ*** ∈ (0, 1)^3^, it holds by Lemma 22 that

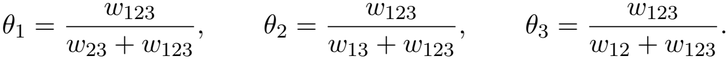

Since ***θ***^*⋆*^ ∈ (0, 1)^3^, the same formulas hold with stars. Therefore by Eq. (6.34),

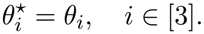

Hence ***θ***^*⋆*^ = ***θ***, as required.

**Remark 34** (Open four-leaf JC problem). *For a fixed binary 4-leaf tree topology under the JC model, determine whether the PLL has a unique interior stationary point*.

## 7 Acknowledgments

All aspects of this project were done in collaboration with AI. This paper is based upon work supported by the National Science Foundation under Grant No. DMS-1929284 while the authors were in residence at the Institute for Computational and Experimental Research in Mathematics in Providence, RI, during the Theory, Methods, and Applications of Quantitative Phylogenomics (Sep 4, 2024 - Dec 6, 2024) program. SR was also supported by NSF grants DMS-2447115 (RTG), DMS-2601545, DMS-2308495, and DMS-2023239 (TRIPODS Phase II), as well as by a Van Vleck Research Professor Award and a Vilas Distinguished Achievement Professorship.

## A Row reduction steps for Lemma 12

Here we verify the asserted row reduction in the proof of Lemma 12. Write *R*_1_, …, *R*_5_ for the rows of the coefficient matrix in Eq. (5.13), and recall that *α, β, γ, δ, τ* are nonzero. The row operations

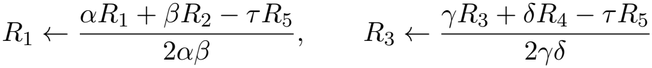

give

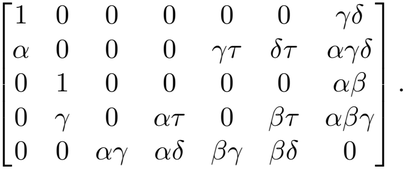

Next, clear the first two columns from the remaining rows using

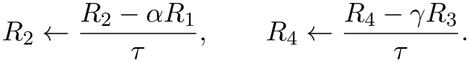

This gives

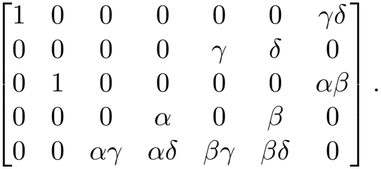

Now simplify the fifth row:

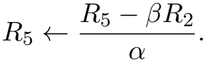

This gives

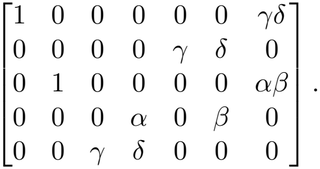

Normalize rows 2, 4, and 5 by dividing them by *γ, α*, and *γ* respectively:

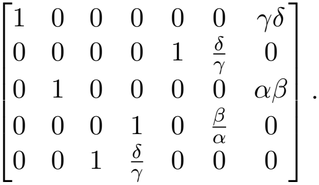

Then clear the fourth-column entry of row 5 using

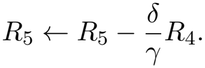

This gives

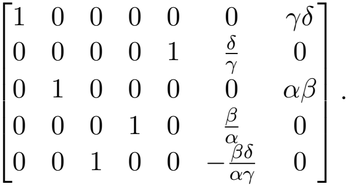

Finally, reordering the rows gives the reduced row echelon form claimed in the proof of Lemma 12.

